# MGAT5-mediated *N*-glycan branching promotes prostate cancer progression

**DOI:** 10.64898/2026.12.15.774156

**Authors:** Libby Blencoe, Feier Zeng, Molly J Sharp, Kirsty Hodgson, Nicoll Matthews, Margarita Orozco-Moreno, Emily Archer Goode, Ziqian Peng, Ella P Dennis, Joseph E. Ippolito, Richard R. Drake, Richard Beatson, Ning Wang, Jennifer Munkley

## Abstract

Alterations in the tumour glycome, including the upregulation of complex tri- and tetra-antennary *N*-glycans, are closely linked to prostate cancer progression. However, the precise role of the key glycosyltransferase alpha-1,6-mannosylglycoprotein 6-beta-N-acetylglucosaminyltransferase (MGAT5) in driving lethal castration-resistant prostate cancer (CRPC) remains incompletely understood. Here, we investigate the clinical significance and functional role of MGAT5-mediated *N*-glycan branching in advanced prostate cancer. Using immunohistochemistry analysis of clinical samples, we show that MGAT5 is expressed in 95% of lethal CRPC tissues. Complementing these data, we demonstrate that core β1,6 N-glycan branching is enriched in prostate cancer cell lines with acquired resistance to enzalutamide or chemotherapy. Knockdown of MGAT5 in prostate cancer cells reduces core β1,6-branching and terminal sialylation, whereas overexpression of MGAT5 upregulates these modifications. When evaluated in an *in vivo* model, knockdown of MGAT5 significantly suppressed prostate tumour growth and metastasis, resulting in significantly prolonged survival times and a reduction in CD14^⁺^ myeloid cell infiltration. Using proteomics, we show MGAT5-mediated *N*-glycan branching induces global proteomic remodelling to alter DNA replication pathways and the pro-inflammatory cell secretome. Finally, we show that pharmacological targeting of this axis with the small-molecule inhibitor PST3.1a reduces β1,6-branched *N*-glycans in prostate cancer cells and suppresses prostate cancer growth *in vitro*, providing proof-of-principle data that targeting this glycan axis represents a promising therapeutic strategy for advanced prostate cancer.

## Introduction

Prostate cancer remains a leading cause of cancer-related mortality among men worldwide, with lethal outcomes driven almost exclusively by metastatic progression (1, 2). While localised disease is highly treatable, patients with advanced prostate cancer inevitably progress to castration-resistant prostate cancer (CRPC) (3). CRPC is characterised by a highly aggressive, androgen-independent phenotype with a profound propensity for metastasis. Despite modern therapeutic advances, including next-generation androgen receptor (AR) signalling inhibitors, metastatic CRPC remains incurable (4). Consequently, there is a critical, unmet clinical need to identify the precise molecular mechanisms that orchestrate aggressive metastatic disease and to discover novel therapeutic vulnerabilities.

Aberrant glycosylation is a well-established hallmark of cancer progression that directly influences tumour cell survival, invasion, and immune evasion (5–7). In prostate cancer, distinct changes in the glycan coat covering the cell surface are closely linked to malignant progression (8–12). Historically, tracking these subtle alterations in the spatial architecture of clinical tumour tissues has been technically challenging. However, advances in Matrix-Assisted Laser Desorption/Ionisation Imaging Mass Spectrometry (MALDI-IMS) have revolutionised the field by enabling the detailed mapping of complex glycan structures directly within the architectural context of the tumour microenvironment (13–15). Utilising MALDI-IMS profiling of clinical tissues, prior studies have identified an upregulation of complex, multi-antennary *N*-glycan branching specifically within advanced CRPC tumours (15). The biosynthesis of these highly branched, complex *N*-glycans is primarily regulated by Golgi-resident enzyme alpha-1,6-mannosylglycoprotein 6-beta-N-acetylglucosaminyltransferase (MGAT5), encoded by the *MGAT5* gene (16). MGAT5, also known as GnT-V, initiates the synthesis of β1,6-branched *N*-linked glycans (17), which are linked to enhanced growth factor signalling (18–22). While elevated MGAT5 expression and its associated *N*-glycan branching have long been linked to metastatic disease in several epithelial malignancies (20, 23), its expression profile in CRPC and its exact role in driving prostate cancer disease progression have not been fully mapped.

A pilot study in 2008 previously investigated MGAT5 in a prostate cancer cell line model, demonstrating that genetic knockdown in an orthotopic xenograft model suppresses metastasis to the pelvic lymph nodes (24). However, this early work did not monitor MGAT5 in clinical patient specimens, the study was limited by a small animal cohort, and the models used did not investigate the role of MGAT5 in systemic survival and metastasis to distant sites. To bridge this gap and complement previous spatial glycomics findings (15), we utilised immunohistochemistry to profile MGAT5 expression in lethal metastatic CRPC tumour samples. This analysis revealed consistent expression of MGAT5 protein in CRPC clinical tissues, identifying a potential correlation between MGAT5 enzyme levels and the hyper-branched *N*-glycan profiles detected in advanced patient cohorts (15). Building upon these clinical findings, we further show that MGAT5 regulates *N*-glycan branching and terminal sialylation in prostate cancer cells. Furthermore, using an *in vivo* intra-cardiac metastasis model, we find that knockdown of MGAT5 suppresses prostate tumour growth and metastasis, prolongs survival times, and correlates with an altered CD14^⁺^ myeloid immune landscape. Proteomics analysis revealed remodelling of the prostate cancer proteome in response to MGAT5 knockdown, with notable alterations to DNA replication proteins and the pro-inflammatory cell secretome. Furthermore, we demonstrate that a small-molecule inhibitor of MGAT5, PST3.1a (25), successfully disrupts *N*-glycan branching in prostate cancer cells to suppress prostate cancer growth *in vitro*. Together, our findings establish MGAT5-mediated *N*-glycan branching as a critical, targetable driver of advanced prostate cancer progression and highlight this biosynthetic pathway as a promising therapeutic avenue for metastatic CRPC.

## Methods

### Clinical samples

The 20 cases of rapid autopsy Formalin-Fixed Paraffin-Embedded (FFPE) tissue samples from prostate-derived tumours growing in bone were kindly provided by Dr. Colm Morrissey (University of Washington) and have been previously published by us (26). Biopsies of metastatic bone sites were obtained from patients with CRPC within hours of death using a cordless drilling trephine (DeWalt Industrial Tool) and model 2422-51-000 trephine (DePuy). Bone cores were fixed in 10% neutral buffered formalin, decalcified with 10% formic acid and paraffin embedded.

### Spatial *N*-glycan MALDI-MSI

Spatial MALDI-MSI of *N*-glycan of FFPE prostate tissue was carried out as described previously (27).

### Immunohistochemistry

Immunohistochemistry (IHC) was performed using the IHC Prep & Detect Kit for Rabbit/Mouse Primary Antibody (Proteintech, PK10019) as described previously (12, 28). Antigen retrieval was carried out by boiling each slide for 40 minutes in 10 mM citrate pH 6.0 followed by staining the tissues with anti-MGAT5 antibody (SantaCruz, sc-293276) at a 1:10 dilution. Nuclei were counterstained with haematoxylin. All tissue was scored as described previously (11) using Qupath (Version 7.0) generating a Histoscore from 1-300 dependent on each cell’s mean DAB. Sections were scored based on their staining intensity, with 0 being assigned to cells with absent staining, 1 to weak staining, 2 to moderate staining and 3 to strong staining. Within each staining intensity, the percentage of epithelial cells (0–100%) with this staining intensity was assigned. This resulted in a Histoscore calculated from the following equation H = 0× (% of cells scored at 0) + 1× (% of cells scored at 1) + 2× (% of cells scored at 2) + 3× (% of cells scored at 3). In line with previous studies, only epithelial cells were scored. A Histoscore < 50 was considered negative, scores of 50–100 were weakly positive/negligible, scores > 100 were recorded as positive, and scores of > 200 were recoded as highly positive (11, 29).

### Immunocytochemistry

Immunocytochemistry was performed as described previously (12, 28). For analysis of cell lines, slides seeded with cells were washed with phosphate buffered saline (PBS) three times, then blocked using 200 µl of 1X Carbo-free™ blocking solution (CFB) (Vector Laboratories, SP-5040) for one hour at room temperature. After another PBS wash, the cells were stained with multiple primary antibodies and lectins all diluted in CFB and left to incubate at 4 °C overnight in the dark. For details of the antibodies used in our study, please see Supplementary Table 1. After three more PBS washes, the cells were incubated with the appropriate secondary antibody for one hour in the dark. Finally, all cells were stained with Hoechst (1:1200, Abcam ab228551) and incubated for 15 minutes. The cells were mounted using ProLong™ Gold Antifade Reagent (ThermoFisher, P36930) on a labelled slide. Each slide was imaged using the Zeiss Axio-Imager (System 4/5) microscope, and the images were processed using Zen Blue microscope software (version 3.2 Blue). Using Fiji Imaging Processing software (version 2.9), the corrected total cell fluorescence (CTCF) was calculated using the formula: CTCF = Integrated Density – (Area of selected cell X Mean fluorescence of background readings) as described previously (30).

For analysis of tumour tissues from the *in vivo* model, wax embedded MGAT5 knockdown or control murine bone tumour tissue samples were washed with Histoclear and rehydrated using decreasing concentrations of ethanol. Antigen retrieval was carried out by boiling the tissues for 20 minutes in sodium citrate buffer at 95 °C followed by staining with the appropriate primary antibody diluted in 1 x CFB buffer overnight at 4°C (please see Supplementary Table 1 for details of the antibodies used). Fluorescent-tagged secondary antibodies diluted in 1 x carbo-free blocking buffer (1:1000) were then used to stain the tissue sections for 1 hour at room temperature. Nuclei were stained using Hoechst diluted 1:1200 in PBS (Abcam, ab228551) for 15 minutes at room temperature. Coverslips were mounted using ProLong™ Gold Antifade Reagent (ThermoFisher; P36930). All slides were imaged using the Zeiss Axio-Imager 4 or 5 microscope and images were processed using Zen Blue microscope software (v.3.2).

### Cell Culture

Cell culture was carried out as described previously (26, 31). PC3 (CRL-1435) and CWR22Rv1 (CRL-2505) cells were purchased from ATCC. Enzalutamide-resistant TRAMPC2 (TRAMPC2^EnzR^) prostate cancer cells were generated previously (32) and were continuously maintained as previously described (33) with the addition of 40 µM enzalutamide (MedChemExpress, HY-70002).The docetaxel resistant CWR22Rv1 (CWR22Rv1^DoceR^) cell line was cultured in RPMI-1640 culture media, and was treated every three passages with 15 nM of Docetaxel (MedChemExpress®, HY-B0011) for 72 hours. The cells were allowed to recover in media for one week before trypsinisation and seeding for immunofluorescence staining.

For knockdown of MGAT5, shRNA lentiviral particles were purchased from Santa Cruz (Heidelberg, Germany) (MGAT5-shRNA sc-40642-V and Control shRNA sc-108080). For overexpression of MGAT5, Lentifect Purified lentiviral particles were purchased from Tebu-Bio (MGAT5 OE 217EX-C0416-Lv242-10 and negative control 217LPP-NEG-Lv242-025-C). Transductions were carried out according to the manufacturer’s instructions using a multiplicity of infection (MOI) of 5 and cells were selected with 2.5 μg/ml puromycin. For the metastasis study, PC3 cells were transduced with Firefly Luciferase Lentivirus (BPS Bioscience, 79692-H) at a MOI of 1 in media containing 5 μg/ml polybrene and selected with 200 μg/ml hygromycin. Luciferase expression was measured with the Luciferase Assay System (Promega, E1500). The cell lines were authenticated using DNA STR analysis and tested every 3 months for mycoplasma contamination.

### Flow cytometry

Samples were stained in triplicate, with each sample being washed twice with ice cold 1x CFB. Cells were then stained with *Phaseolus vulgaris leucoagglutinin* (PHA-L) lectin (Vectorlabs, FL-1111-2) on ice for 30 minutes in the dark. Cells were washed three times in PBS and then resuspended in propidium Iodide (1:1000). Using a BD LSRFortessa™ X-20 Cell Analyzer, 10,000 events were read for each sample and then analysed as described previously (31).

### Cell behaviour assays

Water-Soluble Tetrazolium salt 1 (WST-1) cell proliferation and colony formation assays were carried out as described previously (31, 34). For WST-1 assays, 5000 cells were seeded per cell line in 96 well plates and left to proliferate for 48 hours (WST-1 cell proliferation assay kit, Cayman chemical - 10008883). Then 10 µl of WST-1 reagent was added and left to incubate at 37 °C degrees for 2 hours. The plates were then agitated to ensure colour saturation in each well before being read using a Varioskan™ LUX Multimode Microplate Reader (Thermo Scientific, STEM-LE-1684-LC). PST3.1a was purchased from Cambridge Bioscience (T202996) and cells were treated with the concentrations/times indicated in the figure legends.

For colony formation assays, 100 cells were seeded in triplicate on a 6 well plate and left for 14 days, undergoing a media change halfway through this period. The cells were then fixed with methanol (Sigma-Aldrich®, 67561) and stained using 0.5% crystal violet solution. The individual colonies were counted, and the data were normalised against the controls.

For cell migration assays, 10,000 cells were seeded in a 96 well plate. After 24 hours, a 200 µl filtered tip was used to scratch across each well, the media was discarded, and the wells were washed with PBS. Finally, 120 µl of fresh media were added to each well before the plate was placed in the Incucyte® Live-Cell Analysis System for 72 hours. The subsequent analysis was carried out using software (Sartorius Incucyte™ SX5, Version 2024A) to calculate relative wound density (%) after 72 hours.

### Mouse models

Six-week old male BALB/c immunocompromised (athymic nude) mice (RRID:MGI:2683685) were purchased from Charles River (Kent, UK) and housed in a controlled environment in Optimice cages (Animal Care Systems, Colorado, USA) randomly located in the cage rack with a 12 hour light/dark cycle at 22 °C with ad libitum water and 2018 Teklad Global 18% protein rodent diet containing 1.01% Calcium (Harlan Laboratories, UK). Twenty mice were randomised into two groups to receive single-cell suspensions of 1 × 10^5^ PC3 (control or MGAT5 knockdown) cells/100 μL PBS via injection into the left cardiac ventricle of mice (intra-cardiac injection). Tumour progression was monitored weekly based on bioluminescence using the *in vivo* imaging systems (IVIS, PerkinElmer, Cambridge, UK) for 6 weeks and the images were blinded for data analysis. All procedures complied with the UK Animals (Scientific Procedures) Act 1986 and were reviewed and approved by the local Research Ethics Committees of the University of Leicester under Home Office project licence PP1033143 (Leicester, UK).

### Proteomics

Conditioned media collection was carried out as described previously (35). PC3 control and MGAT5 knockdown cells were grown in FBS-free RPMI media for 48 hours. The conditioned media was collected with a PBS wash. The media was spun at 150 x g for 3 minutes to pellet any debris in the media, and the supernatant was transferred to a 10 kDa 15 mL Amicon spin filter (Millipore; UFC901024) and spun at 3,700 x g until a final volume of 500 µl of concentrated conditioned media. Concentrated conditioned media was then transferred to cryovials and stored at -80 °C until use.

Cell pellets were sonicated in 100 µl of S-trap lysis buffer (50mM TEAB, 5% SDS, pH8). 0.5 ml of each media sample was precipitated using methanol-chloroform method. First, 0.528 µl of Methanol and 66 µl of chloroform were added. The samples were mixed thoroughly by vortexing. 698 µl of water was added and the samples were vortexed again, followed by 15 minutes centrifugation a 4000xG, 4 °C. The top layer was removed and 1 ml of methanol was added, followed by 30 minutes centrifugation at 14000xG, 4 °C. The liquid was removed, the pellets were air dried and redissolved in 50 µl of S-trap lysis buffer.

Protein concentration was determined using BCA protein assay and equal protein amounts (20 µg) were used for digestion. The volumes were adjusted to 20 µl and protein digestion was carried out with S-Trap micro spin columns (Protifi). Proteins were reduced with dithiothreitol (DTT) at final concentration of 20 mM (65 °C, 30 minutes). Cysteines were alkylated by incubation with iodoacetamide (40 mM final concentration, 30 minutes, room temperature in the dark) and then acidified by adding 27.5% Phosphoric acid to a final concentration of 2.5% (v/v). The samples were then loaded onto spin columns in 6 volumes of loading buffer (90% methanol 100 mM TEAB pH 8) and centrifuged at 4000 xg for 30 seconds. The columns were then washed with loading buffer (three times) and the flow through discarded. Proteins were digested with trypsin (Worthington) in 50mM TEAB pH 8.5, at a ratio of 10:1 protein to trypsin, overnight at 37 °C. Peptides were eluted with three washes of the trap; first 50 µl 50 mM TEAB, second 50 µl 0.1% formic acid and third 50 µl 50% acetonitrile with 0.1% formic acid. The solution was frozen then dried in a centrifugal concentrator and reconstituted in 50 µl of 0.1% formic acid 2% Acetonitrile.

For each LC-MS run, 1.5 µL (0.6 µg) of each peptide sample was injected and separated using a Vanquish Neo UHPLC system (Thermo Fisher Scientific). Samples were first loaded and desalted onto a PepMap™ Neo Trap Cartridge (5 mm × 300 µm, Thermo Fisher Scientific) and subsequently separated on a 150 µm × 15 cm C18 column with an integrated emitter (Easy-Spray™, Thermo Fisher Scientific). Separation was achieved using a 10.4 min linear gradient from 5% to 35% mobile phase B (mobile phase A: 0.1% formic acid in water; mobile phase B: 0.1% formic acid in 80% acetonitrile) at a flow rate of 1.5 µL/min, with a total LC-MS run time of 13 minutes.

The eluent was introduced into an Orbitrap Astral Zoom mass spectrometer (Thermo Fisher Scientific) via an Easy-Spray™ ion source operated at a spray voltage of 1,900 V and an ion transfer tube temperature of 290 °C. Orbitrap full-scan MS1 spectra were acquired at a resolution of 240,000 over a scan range of 350–1,300 m/z, with the RF lens set to 40%, an AGC target of 1 × 10, and a maximum injection time of 5 ms. Data-independent acquisition (DIA) MS/MS spectra were collected in the Astral analyser using 218 equal-width isolation windows of 4 m/z (with a 0.5 m/z overlap) spanning 380–1,250 m/z, using a standard AGC target, a maximum injection time of 3 ms, and a normalized higher-energy collisional dissociation (HCD) energy of 25%.

The acquired data was analysed in DIA-NN version 2.2.0 (DIA-NN: neural networks and interference correction enable deep proteome coverage in high throughput against human proteome database (Uniprot UP000005640, version from 2026/05/12) combined with common Repository of Adventitious Proteins (cRAP), Fragment m/z: 200-1800, enzyme: Trypsin, allowed missed-cleavages: 1, peptide length: 7-30, precursor m/z 300-1250, precursor charge: 2-4, Fixed modifications: carbamidomethylation(C), Variable modifications: Oxidation(M), Acetylation(N-term). Precursor and protein level FDR vas set to 0.01. The results in a form of report.pg_matrix were further processed using Perseus (version 1.6.15) software package. Media and cell lysates were analysed individually. Only proteins with at least 70% valid values in at least one of the experimental groups were used for analysis. Remaining missing values were treated as censored and imputed from the low tail of normal distribution. The differences between experimental groups were identified using Student t-test at permutation-based FDR<0.05. Gene ontology analysis of the proteomics data was performed using STRING-db Version 12.5 (36).

### ELISA assays

For enzyme linked immunosorbent assays (ELISA) assays, conditioned media was collected as described above and run on sandwich ELISA assays for CXCL5 (Proteintech, KE00271) and Galectin-3 binding protein (LGALS3BP) (Proteintech, KE00155). Sample dilutions and ELISA assays were performed according to the manufacturer’s instructions. Triplicate repeats of duplicate samples were used for comparison. Standards of each protein were run against the control and MGAT5 knockdown samples and incubated with detection antibody, streptavidin HRP, and TMB substrate. The reaction was stopped using a stop solution and the absorbance of each well was measured immediately at 450 nm on the Varioskan LUX Multimode Microplate Reader (ThermoFisher). Using the standards, a four-parameter logistic curve was generated, and the concentrations of the proteins in each sample were calculated against this using Prism GraphPad v.11. The concentrations for the control and knockdown groups were averaged and tested for significance with a t-test and plotted using Prism GraphPad v.11.

### Statistical analysis

Statistical analyses were conducted using the GraphPad Prism software (version 11) using suitable tests as described in each figure legend. Data are presented as the mean of three independent samples ± standard error of the mean (SEM). Statistical significance is denoted as *p<0.05, **p<0.01, ***p<0.001 and ****p<0.0001.

## Results

### 1. Expression of MGAT5 in lethal metastatic CRPC tissues and therapy-resistant cell models

Alterations in the tumour glycome are closely linked to prostate cancer progression. Spatial *N*-glycan mass spectrometry imaging (MALDI-MSI) has previously demonstrated that CRPC tissues exhibit an aberrant upregulation of complex tri- and tetra-antennary N-glycans within tumour regions (**Figure 1A**) (15). Based on these spatial glycomic findings, we predicted that the key glycosyltransferase responsible for initiating this *N*-glycan branching (MGAT5) would be highly expressed in advanced disease. To evaluate this hypothesis, we analysed MGAT5 protein levels in human patient tissues using immunohistochemistry across a cohort of 20 treatment-resistant metastatic CRPC tumours. We detected MGAT5 expression in 19/20 (95%) of the lethal CRPC tissue sections tested (defined as Histoscore >100) (**Figure 1B**). These clinical data demonstrate that MGAT5 expression is a consistent feature of lethal CRPC, suggesting that upregulation of this enzyme may correlate with the enriched branched *N*-glycan profiles previously identified in advanced prostate tumours.

**Figure 1.**
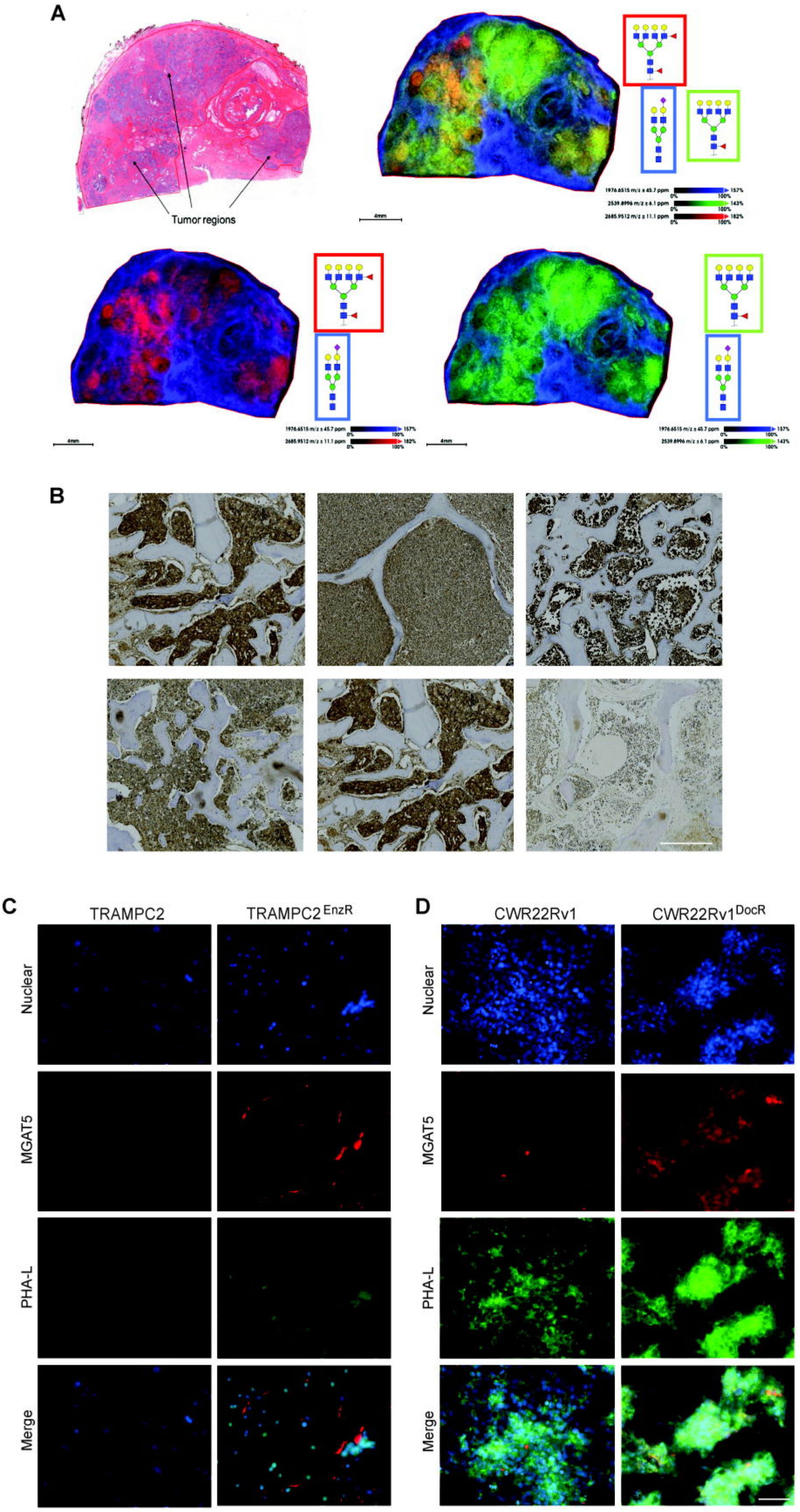
Expression of MGAT5 in lethal metastatic CRPC tissues and therapy-resistant cell line models. (**A**) Spatial *N*-glycan MALDI-MSI detection of MGAT5-product *N*-glycans in a Gleason 4+4 prostate cancer tumour. Top left, H&E stain with tumour areas highlighted. Top right, three colour overlay of a stroma localized *N*-glycan, m/z = 1976.65 (Hex5HexNAc4; blue); and two tetra-saccharide tumour glycans at m/z = 2539.89 (Hex7HexNAc6dHex1; green) and at m/z = 2685.95 (Hex7HexNAc6dHex2; red). Bottom left, two colour overlay, m/z =1976.65 (blue) and m/z 2586.95 (red). Bottom right, two colour overlay, m/z =1976.65 (blue) and m/z 2539.89 (green). (**B**) Immunohistochemistry analysis of MGAT5 levels in 20 previously published (26) rapid autopsy samples from prostate-derived tumours growing in bone. MGAT5 was detected in 19/20 (95%) of bone metastasis tumours (defined as Histoscore >100). (**C**) Immunofluorescence analysis of drug sensitive and enzalutamide-resistant TRAMPC2 (TRAMPC2^Enz^) prostate cancer cells (32). TRAMPC2^EnzR^ cells have upregulation of MGAT5 and increased levels of core β1,6 N-glycan branching (detected using PHA-L lectin). (**D**) Immunofluorescence analysis of drug sensitive and docetaxel-resistant CWR22Rv1 (CWR22Rv1^DocR^) prostate cancer cells. CWR22Rv1^DocR^ cells also have upregulation of MGAT5 and increased levels of core β1,6 *N*-glycan branching (detected using PHA-L lectin). Scale bar is 50 μm. For panels B-D, three technical and three biological repeats were performed for each experiment and representative data are shown.

Next, to complement our clinical tissue findings and investigate whether this pathway might be selected for during treatment failure, we monitored MGAT5 and *N*-glycan branching levels in prostate cancer cell lines with acquired resistance to either the second-generation androgen receptor (AR) antagonist enzalutamide or standard-of-care chemotherapy. Expression analysis revealed increased levels of MGAT5 in enzalutamide-resistant and docetaxel-resistant sublines compared to parental, drug-sensitive control cells. Furthermore, profiling with *Phaseolus vulgaris* leucoagglutinin PHA-L lectin (which recognises β1,6-GlcNAc branched *N*-glycans (37)) showed enhanced *N*-glycan branching in the treatment resistant populations (**Figure 1C,D**). These findings confirm that branched *N*-glycans are enriched in treatment-resistant prostate cancer, thereby suggesting a link between therapy resistance and the aberrant glycomic landscape of advanced disease.

### 2. MGAT5 regulates *N*-glycan branching and correlates with increased sialylation in prostate cancer cells

To validate the biochemical role of MGAT5 in driving aberrant *N*-glycan remodelling in advanced prostate cancer, we modulated its expression in prostate cancer cell line models. We stably overexpressed MGAT5 in CWR22Rv1 cells, an androgen receptor variant 7 (AR-V7)-positive line that models the transition to castration resistance. Reciprocally, we performed shRNA-mediated knockdown of MGAT5 in PC3 cells, which exhibit high baseline levels of the enzyme (Supplementary Figure 1). To confirm that altering MGAT5 expression remodels the prostate cancer glycome, we performed lectin profiling. Assessment with PHA-L lectin revealed increased levels of *N*-glycan branching in CWR22Rv1 cells following overexpression of MGAT5 (**Figure 2A,B**). Conversely, knockdown of MGAT5 in PC3 cells resulted in decreased levels of PHA-L lectin staining (**Figure 2C,D**). These findings verify that MGAT5 regulates the expression of complex multi-antennary *N*-glycan branching in prostate cancer cells. Next, as highly branched tri- and tetra-antennary *N*-glycans expand the structural scaffold available for subsequent capping modifications, we tested whether MGAT5-driven branching might correlate with sialylation levels in prostate cancer. Overexpression of MGAT5 in CWR22Rv1 cells led to a significant increase in overall sialylation levels (monitored using pan-Lectenz which detects global sialylation and α2,3 Lectenz which detects α2,3 sialylation levels), whereas knockdown of MGAT5 in PC3 cells significantly decreased sialylation levels (**Figure 2E,F**). This suggests that in prostate cancer cells the underlying β1,6-branched core can limit the capacity for downstream sialylation. Taken together, our data identify MGAT5 as a master regulator of *N*-glycan architecture in prostate cancer that not only regulates complex β1,6-branching but may also contribute to altered sialylation levels in CRPC tissues.

**Figure 2.**
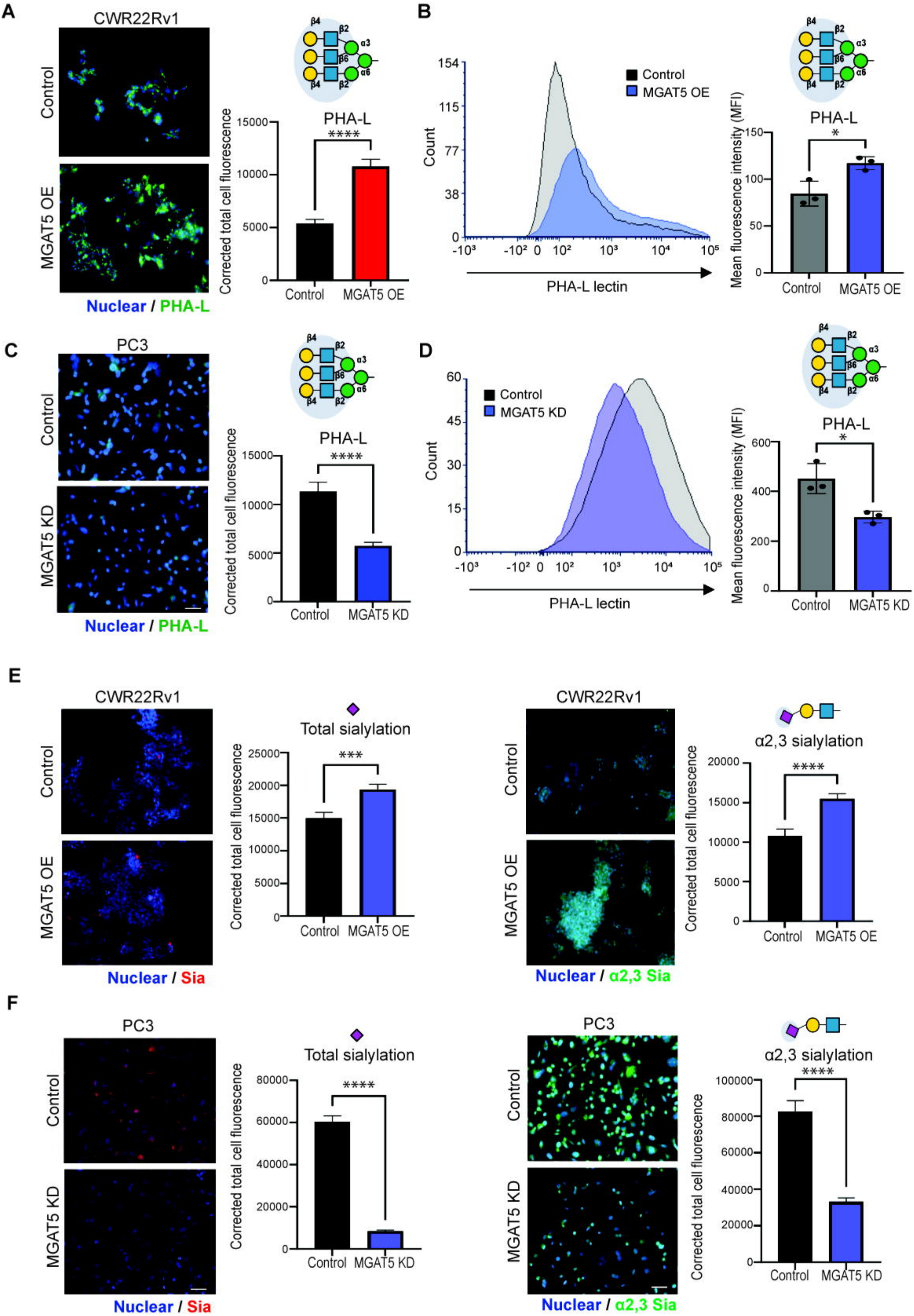
**MGAT5 regulates *N*-glycan branching and correlates with increased sialylation in prostate cancer cells**. (**A**-**D**) Detection of complex-type *N*-glycans containing a β1,6-linked GlcNAc branching (found on tri- and tetra-antennary *N*-linked structures) using PHA-L lectin. (A) PHA-L lectin immunofluorescence analysis shows CWR22Rv1 cells with overexpression of MGAT5 have increased levels of tri- and tetra-antennary *N*-linked structures (p<0.0001). (B) PHA-L lectin flow cytometry analysis shows CWR22Rv1 cells overexpressing MGAT5 have increased levels of core β1,6 *N*-glycan branching compared to control cells (n=3, unpaired t test, p=0.0340). (C) PHA-L lectin immunofluorescence analysis shows PC3 cells with knockdown of MGAT5 have decreased levels of tri- and tetra-antennary *N*-linked structures (p<0.0001). (D) PHA-L lectin flow cytometry analysis shows PC3 MGAT5 knockdown cells have decreased levels of core β1,6 *N*-glycan branching compared to control cells (n=3, unpaired t test, p=0.0090). (**E**-**F**) Immunofluorescence analysis of total sialylation levels (using pan-Lectenz (56)) and α2,3 sialylation levels (using α2,3 Lectenz) in prostate cancer cells. (E) CWR22Rv1 cells with overexpression of MGAT5 have increased levels of both total sialylation (Welch’s t test, p<0.004) and α2,3 sialylation (Welch’s t test, p<0.004). (F) PC3 cells with knockdown of MGAT5 have decreased levels of both total sialylation (Welch’s t test, p<0.0001) and α2,3 sialylation (Welch’s t test, p<0.0001). Scale bar is 50 μm. For panels A–F, three technical and three biological repeats were performed for each experiment and representative data are shown.

### 3. Knockdown of MGAT5 suppresses prostate cancer metastasis, prolongs survival *in vivo*, and alters the tumour immune microenvironment

To establish the functional role of MGAT5-mediated *N*-glycan branching in prostate cancer progression, we first evaluated the consequences of enzyme depletion *in vitro*. Stable shRNA-mediated knockdown of MGAT5 in PC3 cells significantly suppressed cell proliferation, colony formation, and cell migration rates (**Figure 3A-C**). Next, we utilised an intra-cardiac injection model to evaluate whether knockdown of MGAT5 would limit prostate cancer metastasis. Mice bearing PC3 tumours with MGAT5 knockdown exhibited a significant reduction in overall systemic tumour growth and metastatic progression, as well as significantly increased survival times (**Figure 3D-I**). To investigate the downstream tissue changes underlying this reduction in disease progression, we harvested and analysed the resulting tumours. PHA-L lectin immunofluorescent profiling confirmed that the MGAT5 knockdown tumours retained a marked reduction in PHA binding, verifying that the loss of complex β1,6-GlcNAc branched architectures was sustained throughout the *in vivo* time course (**Figure 3J**). Interestingly, evaluation of the host immune landscape within these excised tumours revealed that while MGAT5 knockdown led to a decrease in the infiltration of CD14^⁺^ myeloid cells (**Figure 3K**), there was an increase in the infiltration of CD45^⁺^ immune cells (**Figure 3L**), suggesting a potential correlation between increased *N*-glycan branching and the establishment of an altered, potentially immunosuppressive tumour microenvironment during advanced disease progression. Collectively, our findings identify MGAT5-mediated *N*-glycan branching as a critical driver of advanced prostate cancer that influences both systemic tumour cell dissemination and the host immune response.

**Figure 3.**
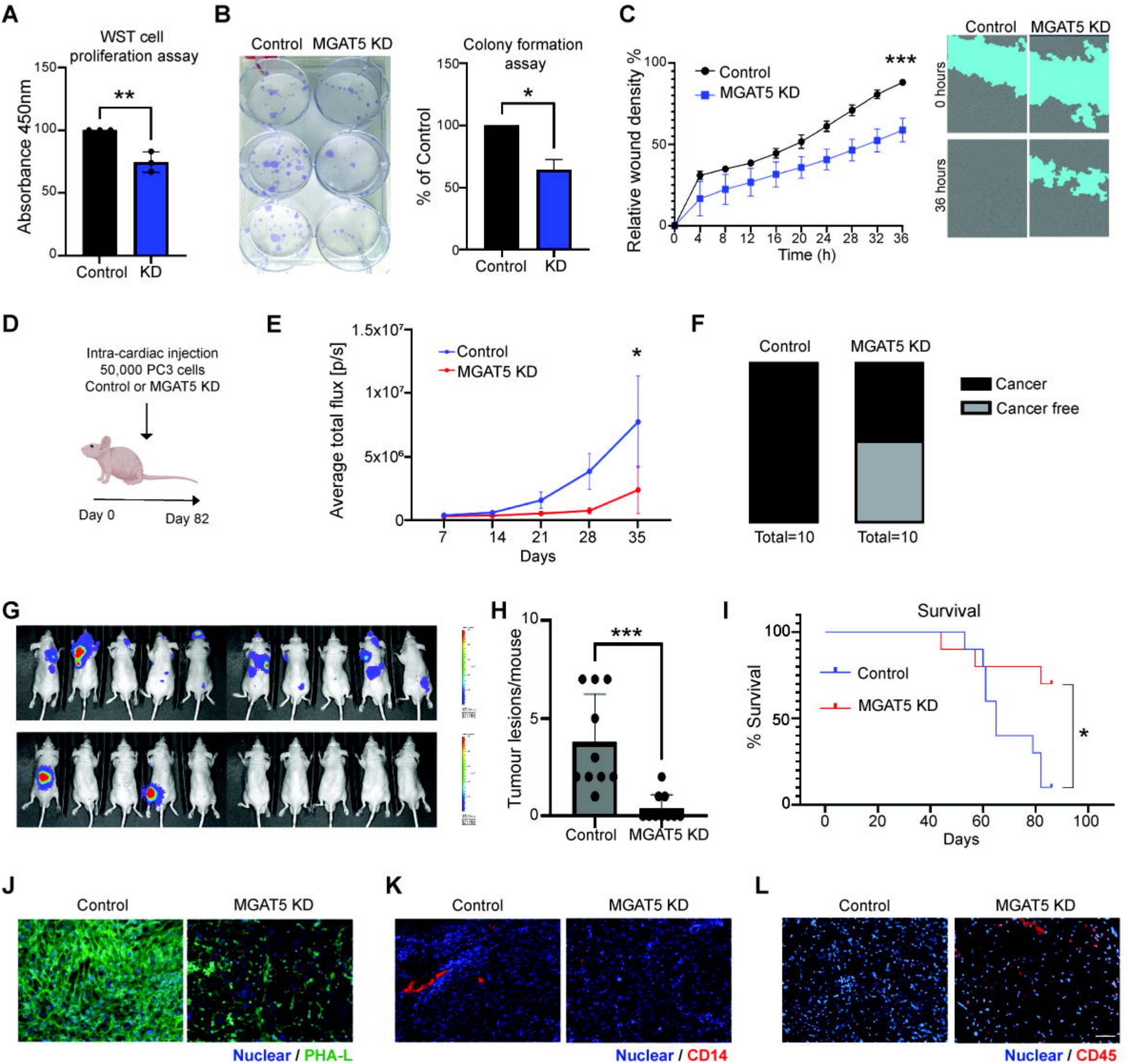
Knockdown of MGAT5 suppresses prostate cancer metastasis, prolongs survival *in vivo*, and alters the tumour immune microenvironment. (A) WST cell proliferation assays show PC3 prostate cancer cells with knockdown of MGAT5 have significantly reduced proliferation rates over 48 hours compared to control PC3 cells (p=0.0195). (B) Knockdown of MGAT5 in PC3 cells significantly reduced colony formation over 14 days (p= 0.0118). (C) Migration assays show MGAT5 knockdown reduces the migration rates of PC3 cells over 36 hours (p=0.0007). (D) Luciferase tagged PC3 cells (control or MGAT5 knockdown) were injected into BALB/c nude mice via intra cardiac injection. (E-H) IVIS results show MGAT5 knockdown in PC3 cells inhibited tumour initiation and progression. (E) Tumour burden is significantly reduced in the MGAT5 knockdown group (two-way ANOVA, SEM, *p < 0.05). (F) cancer incidence on week 6, (G) IVIS images on week 6 from mice dorsal view, (H) tumour lesion numbers on week 6 were significantly reduced in the MGAT5 knockdown group compared to the control group (unpaired t test, p < 0.005). (I) Mice bearing MGAT5 knockdown PC3 tumours have significantly improved survival rates compared to control mice (n=10, Logrank Mantel-Cox test, p < 0.05). (J) PHA-L lectin immunofluorescence analysis of PC3 tumours growing in mouse tibias shows MGAT5 knockdown reduces the levels of tri- and tetra-antennary N-linked structures. (K,L) Immunofluorescence analysis shows MGAT5 knockdown tumours have decreased levels of CD14+ myeloid cells and an increase in the infiltration of CD45^⁺^ immune cells. Scale bar is 50 μm.

### 4. Proteomic profiling reveals that MGAT5 depletion suppresses DNA replication machinery and alters the immunomodulatory secretome

To investigate the molecular mechanisms through which MGAT5-mediated *N*-glycan branching promotes prostate cancer progression, we performed proteomic profiling of both control and MGAT5 knockdown PC3 cells. Bioinformatic analysis identified 1388 proteins as significantly upregulated, and 1361 as significantly downregulated following MGAT5 depletion (q < 0.05) (Supplementary Table 1) and revealed that the loss of complex β1,6-GlcNAc branched structures induces alterations in biological pathways (**Figure 4A,B** and Supplementary Table 2). Consistent with the suppressed tumour growth observed previously, Gene Ontology analysis highlighted ‘DNA replication’ as a significantly decreased biological process, evidenced by the downregulation of proliferating cell nuclear antigen (PCNA). Our proteomic dataset also provided mechanistic insights into the altered immune landscape response observed *in vivo*. Among the significantly downregulated proteins in the MGAT5 knockdown cells were key microenvironmental modulators. Using ELISAs, we confirmed a significant reduction in the chemokines CXCL5, and LGALS3BP in the secretome of MGAT5 knockdown cells (**Figure 4C**). Given that CXCL5 and the Galectin-3/LGALS3BP axis are established mediators of myeloid cell chemotaxis and monocyte-macrophage survival (38, 39), their suppression in the prostate cancer secretome identifies a potential underlying molecular mechanism for the decreased infiltration of CD14+ myeloid cells in MGAT5 knockdown tumours. Finally, immunocytochemical analysis of excised tumours from our *in vivo* intra-cardiac metastasis model showed that, MGAT5 knockdown tumours have reduced levels of Galectin-3, and consistent with the suppressed ‘DNA replication’ signature identified by our proteomics study, prostate tumours with reduced MGAT5 also exhibit a reduction in PCNA expression levels compared to control tumours (**Figure 4E**). In summary, our data reveal that MGAT5-mediated *N*-glycan branching induces global proteomic remodelling to downregulate DNA replication pathways and alter the pro-inflammatory cell secretome.

**Figure 4.**
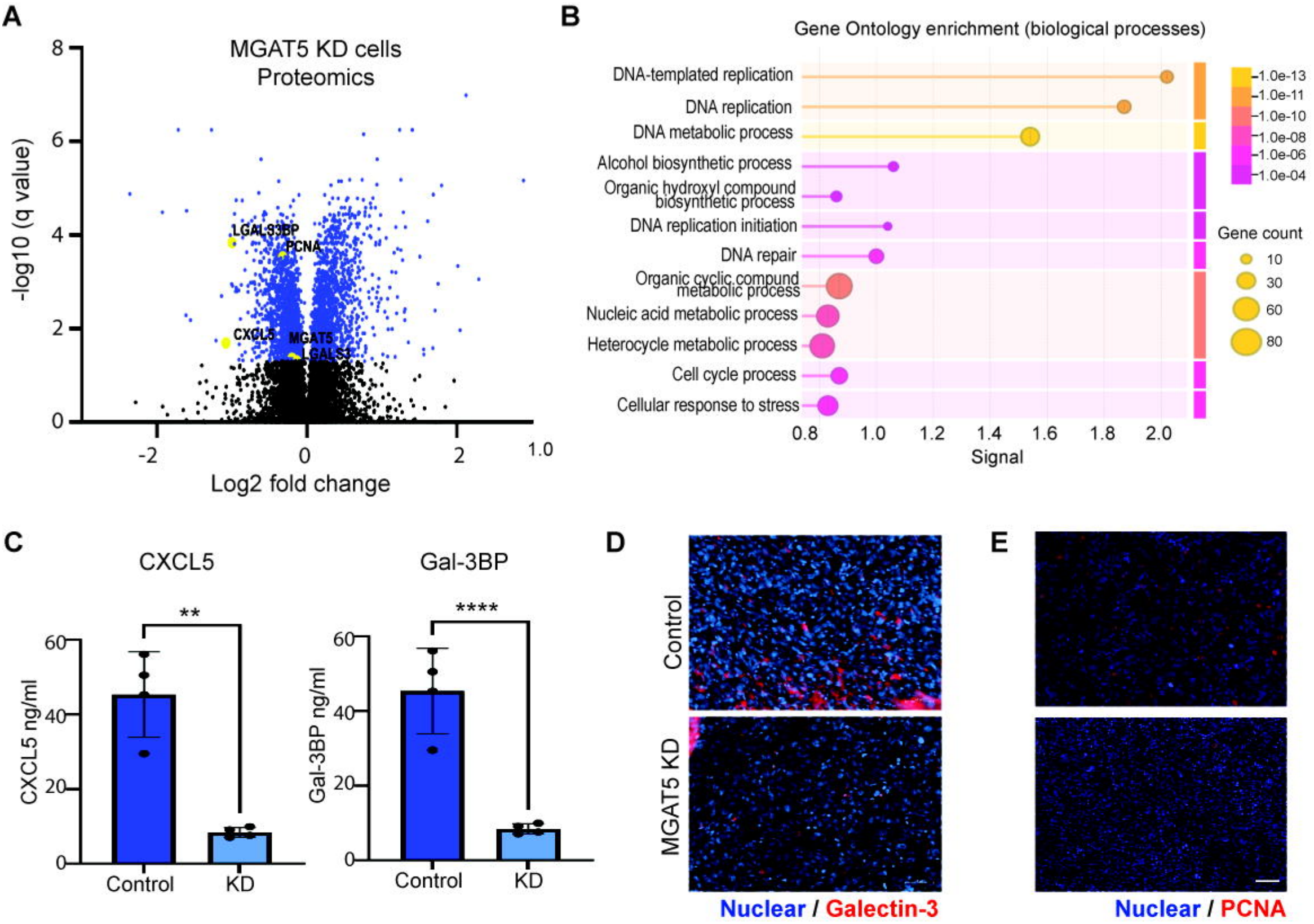
**Proteomic profiling shows that MGAT5 knockdown suppresses DNA replication machinery and alters the immunomodulatory secretome**. (**A**) Volcano plot showing proteins expression changes in proteomics analysis of PC3 cells with knockdown of MGAT5. 1388 proteins were significantly upregulated and 1361 proteins were significantly downregulated (q<0.05). (**B**) Gene Ontology enrichment analysis shows downregulation of ‘DNA replication’ in MGAT5 knockdown cells. (**C**) Analysis of CXCL5, and Galectin-3BP in conditioned media samples from control PC3 cells and PC3 cells with knockdown of MGAT5. (**D,E**) Analysis of PC3 tumours from the mouse model presented in Figure 3 shows tumours with knockdown of MGAT5 have reduced levels of Galectin-3 and PCNA. Scale bar is 50 μm.

### 5. Inhibition of MGAT5 impairs *N*-glycan branching and suppresses prostate cancer growth

To assess the translational potential of targeting this pathway pharmacologically, we investigated whether small molecule inhibition of MGAT5 can recapitulate the phenotype observed in our genetic knockdown model. Treatment of CWR22Rv1 and PC3 cells with PST3.1a, a highly selective small molecule inhibitor of MGAT5 (25), resulted in a reduction in PHA binding across both cell lines, verifying that the inhibitor successfully impairs β1,6-branched *N*-glycan synthesis. We next evaluated the functional consequences of chemical inhibition of MGAT5 on prostate cancer cell proliferation *in vitro*. Small molecule inhibition of MGAT5 via PST3.1a led to a significant suppression of cell proliferation rates in both CWR22Rv1 and PC3 prostate cancer cell models (**Figure 5**). Collectively, these *in vitro* findings provide proof-of-principle data to show that MGAT5-mediated *N*-glycan branching can be targeted pharmacologically in prostate cancer, opening new avenues for the future development of glycan-targeted therapeutics for advanced disease.

**Figure 5.**
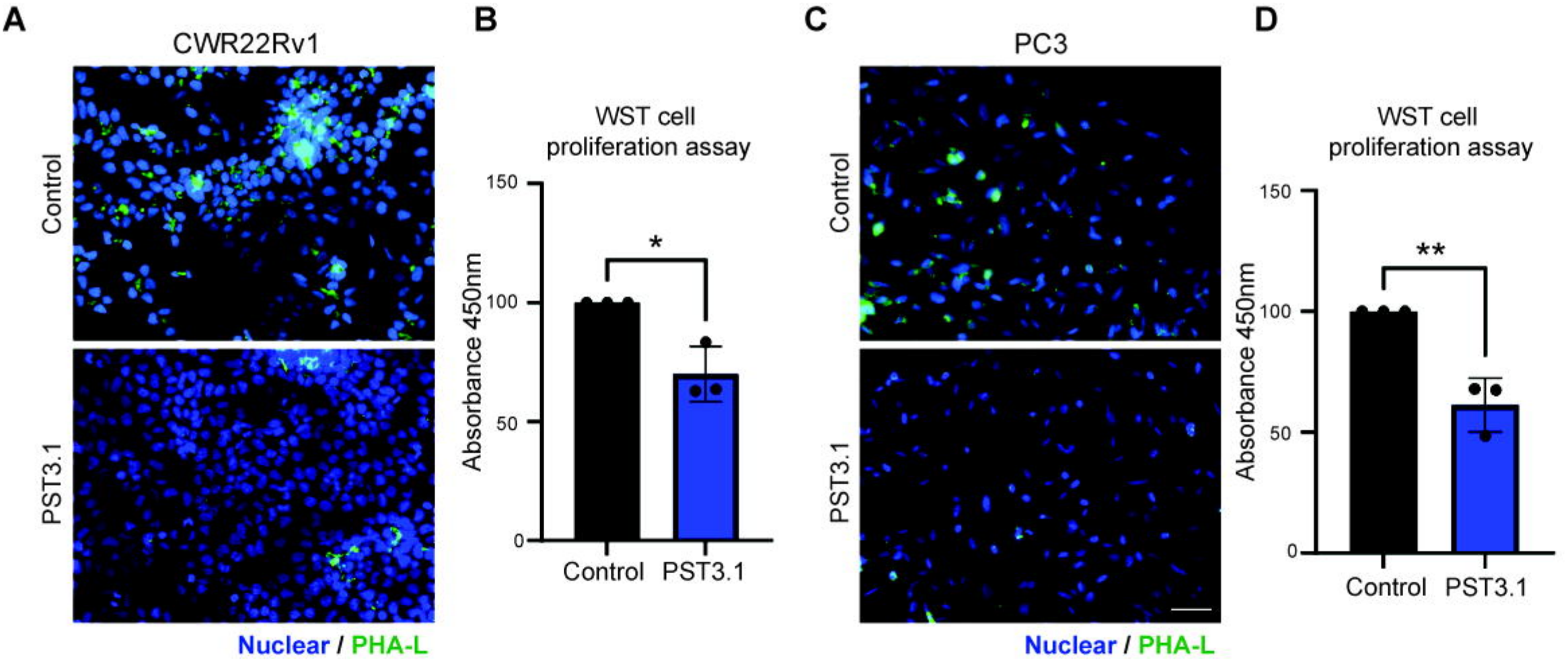
**Inhibition of MGAT5 impairs *N*-glycan branching and suppresses prostate cancer growth**. (**A**) Treatment of CWR22Rv1 cells with 2 uM PST3.1a reduces the levels of tri- and tetra-antennary *N*-linked glycan structures (monitored using PHA-L lectin immunofluorescence). Cells were pre-treated for 72h, then seeded and after 24h fixed and stained. (**B**) Treatment of CWR22Rv1 cells with PST3.1a suppresses cell proliferation compared to control cells (measured using a WST cell proliferation assay, cells were pre-treated for 48h then the assay was seeded, with readings then taken after a further 24h). (**C**) Treatment of PC3 cells with 2 uM PST3.1a reduces the levels of tri- and tetra-antennary *N*-linked glycan structures (monitored using PHA-L lectin immunofluorescence). Cells were pre-treated for 72h, then seeded and after 24h fixed and stained. (**D**) Treatment of PC3 cells with PST3.1a suppresses cell proliferation compared to control cells (measured using a WST cell proliferation assay). Cells were pre-treated for 48h then the assay was seeded, with readings then taken after a further 24h). Scale bar is 50 μm.

## Discussion

Altered glycosylation is a hallmark of malignancy that holds profound promise for the development of new therapeutic strategies in oncology (5, 6, 40, 41). Here, we demonstrate that MGAT5-mediated β1,6-GlcNAc *N*-glycan branching promotes prostate cancer progression and is a driver of advanced disease. In line with previous studies that identified enriched tri- and tetra-antennary *N*-glycan profiles in CRPC (15), our clinical tissue profiling shows that MGAT5 is expressed in 95% of lethal metastatic CRPC tissues. Furthermore, we show that in prostate cancer cell line models with acquired resistance to enzalutamide or chemotherapy, both MGAT5 and branched *N*-glycans are upregulated, suggesting that this axis may be selected for under therapeutic pressure. Using knockdown and overexpression models, we show that depleting MGAT5 inhibits β1,6-GlcNAc *N*-glycan branching and reduces sialylation levels in prostate cancer cells, two glycan modifications that are closely linked to oncogenic signalling and malignancy (42, 43).

To investigate the functional consequences of MGAT5 knockdown, we utilised an advanced pre-clinical intra-cardiac injection model, which bypasses the early steps of the metastatic cascade (such as local invasion and intravasation). This approach significantly advances earlier orthotopic models (24), by allowing us to demonstrate a specific role for MGAT5 during the post-intravasation phase of prostate cancer metastasis, including systemic survival and secondary organ colonisation. Our findings show that knockdown of MGAT5 leads to a significant reduction in prostate tumour growth and metastatic dissemination, resulting in significantly prolonged survival times, and decreases in the infiltration of host CD14^+^ myeloid cells into the tumour microenvironment.

Advanced tumour cells frequently display hypersialylated and hyper-branched glycan coats that play functional roles in metastasis and immune evasion (44, 45). The loss of *N*-glycan branching and the alteration of the host immune landscape within MGAT5 knockdown tumours suggest that MGAT5-mediated *N*-glycan branching leads to alterations in the tumour microenvironment to promote disease progression. Our proteomics study shows that MGAT5 depletion leads to changes in DNA replication pathways, highlighted by the downregulation of PCNA, a master orchestrator of replication fork machinery (46, 47), which we validated in our harvested *in vivo* tumour specimens. Furthermore, MGAT5 knockdown also suppressed CXCL5, LGALS3 and LGALS3BP. Given that CXCL5 and the LGALS3/LGALS3BP axis are established regulators of myeloid cell chemotaxis and monocyte-macrophage survival (38, 39, 45, 48), their suppression in the prostate cancer secretome provides a direct, potential mechanistic insight for the reduced CD14^⁺^ immune cell infiltration detected in our MGAT5 knockdown tumours. Based on these data, we propose a model wherein tumour-expressed MGAT5 generates a pro-inflammatory, immunosuppressive glyco-shield that actively recruits myeloid-derived cells to support metastatic growth.

A key insight into how MGAT5 drives cancer progression lies in its ability to regulate cell-surface architecture and cell signalling (49). It is worth noting that this aberrant branching phenotype is not solely dependent on MGAT5 expression alone, but is also modulated by MGAT3, which can compete for the same glycan substrates (50). Although not investigated in this study, MGAT3 is reported to become downregulated or mislocalised during the transition to aggressive CRPC (51). Beyond direct enzymatic competition, broader organelle dynamics also govern this process (52). Recent work in prostate cancer demonstrates that the downregulation of endoplasmic reticulum–plasma membrane (ER–PM) junction proteins (STIM1 and ORP5) induces Golgi fragmentation and dispersal, which displaces competing glycosyltransferases such as MGAT3 and accelerates the conversion of high-mannose precursors into MGAT5-modified, pro-metastatic glycans (52). Once synthesised, these highly branched, complex N-glycans act as ligands for galectins to assemble a dense cell-surface carbohydrate-lectin lattice. This lattice structure acts as a physical shield that can prevent the endocytosis, internalisation, and eventual lysosomal degradation of critical membrane-bound growth factor receptors (including EGFR, TGFβR, and IGFR) (53, 54). By trapping these receptors on the plasma membrane, MGAT5 expression may lower the threshold for ligand activation, sustaining hyper-activated, cell-autonomous oncogenic signalling loops that drive uncontrolled growth and high motility in advanced disease (55). Our findings build upon these insights by demonstrating that breaking this lattice via MGAT5 inhibition can disrupt nuclear machinery to suppress core DNA replication-associated proteins like PCNA. Finally, our study delivers proof-of-principle evidence that MGAT5-mediated β1,6-N-glycan branching represents a translational vulnerability. Pharmacological inhibition of MGAT5 using the oxaphosphinane small-molecule inhibitor PST3.1a (25) successfully phenocopied our genetic knockdown phenotypes *in vitro*, inducing a reduction in PHA-L-reactive β1,6-branched structures to suppress prostate cancer cell proliferation. These findings mirror the compound’s efficacy in other aggressive malignancies, such as glioblastoma (25), and reinforce its utility as a tool to disrupt aberrant *N*-glycan structures.

In conclusion, our data identify MGAT5-mediated glycosylation as a regulator of prostate cancer metastasis and immune evasion. By bridging clinical patient tissue profiling with advanced preclinical metastasis models and global proteomics, our study demonstrates that the MGAT5 biosynthetic axis is likely selected for during the development of CRPC and therapy failure. Functionally, our findings reveal that MGAT5-driven β1,6-branched *N*-glycans drive both tumour proliferation through essential DNA replication machinery like PCNA, while also promoting an immunosuppressive microenvironment characterised by CD14^⁺^ myeloid infiltration and a pro-inflammatory cell secretome. Importantly, our work provides proof-of-principle evidence that the MGAT5 axis represents a translational vulnerability. Together, these insights identify MGAT5 targeting as a promising, novel avenue to overcome treatment resistance and improve outcomes for patients facing incurable metastatic CRPC.

## Figure legends

**Supplementary Figure 1.** Validation of prostate cancer cells with overexpression or knockdown of MGAT5. (**A**) Immunofluorescence analysis of CWR22Rv1 cells with overexpression of MGAT5. (**B**) Immunofluorescence analysis of PC3 cells with knockdown of MGAT5. Scale bar is 50 μm.

**Supplementary Table 1.** Details of antibodies and lectins used in the study.

**Supplementary Table 2.** Proteomics analysis of PC3 cells with knockdown of MGAT5.

## Acknowledgements

We thank the patients and their families, Pete Nelson, Evan Yu, Heather Cheng, Bruce Montgomery, Jessica Hawley, Mike Schweizer, Daniel Lin, Funda Vakar-Lopez, Michael Haffner, Martine Roudier, Lawrence True, Meagan Chambers, Colm Morrissey, and the rapid autopsy teams for their contributions to the University of Washington Medical Center Prostate Cancer Donor Rapid Autopsy Program. The authors would also like to thank Professor Colm Morrissey for kindly providing the rapid autopsy bone metastasis tissues for analysis in our study.

## Funding

This work was funded by Prostate Cancer Research (grant reference 6974), the Medical Research Council [MR/R015902/1], Prostate Cancer UK [RIA21-ST2-006] and the JGW Patterson Foundation. This work is also supported by the Pacific Northwest Prostate Cancer SPORE (P50CA97186), the PO1 NIH grant (PO1 CA163227), the Prostate Cancer Foundation, the Institute for Prostate Cancer Research (IPCR) and JEI and RRD funding (R01CA282022).

## Author contributions

LB and NM performed immunohistochemistry analysis of clinical tissues. KH created stable cell lines for the study. EAG created and validated docetaxel resistant cell lines for the study. LB and MOM carried out immunofluorescence and flow cytometry analysis of cell lines. LB, MOM and ZP performed *in vitro* cell behaviour assays. FZ and NW performed the *in vivo* studies. LB and MS performed immunofluorescence analysis of tumours from the *in vivo* models. MS and LB carried out ELISA assays. LB, MOM and NM carried out bioinformatics analysis of proteomics data. JM, NW, KH, MOM and RB verified the underlying data. LB, JM and NW designed, analysed and interpreted the study. NW, FZ, LB, MOM, KH, ED, NM and ZP contributed to experimental design and critical review of the manuscript. JM, NW, KH, MOM, ED and RB contributed to funding acquisition. JM, NW, KH, MOM and ZP contributed to project supervision. JM wrote the original manuscript draft, made the figures, and is senior and corresponding author. All authors read the manuscript, agreed with the content, and were given the opportunity to provide input.

## Data Availability Statement

The data that support the findings of this study are available from the corresponding author upon reasonable request.

## Notes

### Competing Interest Statement

The authors have declared no competing interest.

