## Supplementary figures and images for "MGAT5-mediated *N*-glycan branching promotes prostate cancer progression"

### Supplementary Figure 1

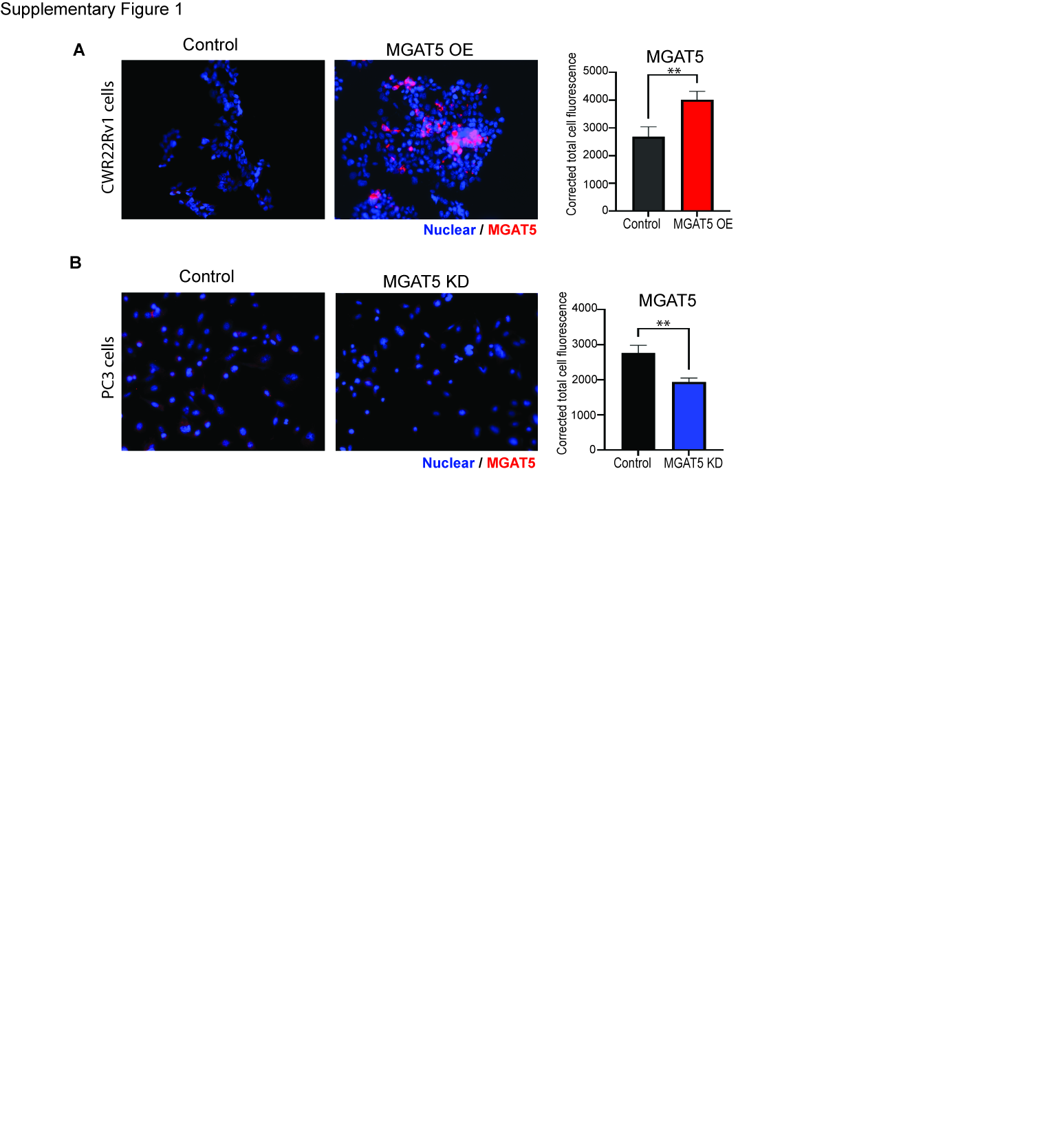
